# Intestinal lymphocytes are a reservoir of replicating hepadnavirus in persistent overt and occult infections in woodchuck model of hepatitis B

**DOI:** 10.64898/2026.12.10.772970

**Authors:** Patricia M Mulrooney-Cousins, Norma D. Churchill, Tomasz I. Michalak

**Author notes:** Corresponding author: Tomasz I Michalak.

## Abstract

Hepatitis B virus and woodchuck hepatitis virus (WHV) infect hepatocytes and the immune system. Lymphotropic viruses may reside in the gut-associated lymphatic tissue (GALT) where their replication can be augmented by immune activation. Our aims were to recognize whether WHV infection engages GALT, if replicating virus persists there during chronic hepatitis (CH) and occult infection, and if replication in intestinal lymphocytes can be altered by mitogenic stimulation. To investigate, small intestines and intestine intraepithelial (IELs), lamina propria (LPLs) and Peyer patch lymphocytes from woodchucks with CH (n = 13), seropositive occult infection (SOI, n = 18) and primary seronegative infection (POI, n = 4) were assessed for WHV and its replication. WHV was detected in all animals with CH and SOI, in one of four with POI, while replicative cccDNA and/or mRNA in close to 85% intestines from CH and 25-30% from SOI or POI. All IELs and most LPLs from CH, and 25-70% of those from SOI and POI, supported replication. WHV derived from IELs infected healthy woodchucks. Mitogenic stimulation of IELs augmented WHV transcription, but sporadically in LPLs, implying that replication was triggered. Hepadnavirus replication in a microenvironment subjected to local immune activation suggests that GALT, which is a major part of the body’s immune system, serves as a reservoir where virus persists and infection can be reactivated. This might contribute to local inflammatory and prooncogenic alterations.

## Introduction

Hepatitis B virus (HBV) is a prototype of the growing family of *Orthohepadnaviridae* [1]. The virus remains a life-threatening pathogen, albeit safe and effective vaccines have been available for decades. HBV is responsible for overt chronic infection in an estimated 254 million people globally, ∼1.2 million new symptomatic infections annually, and ∼1.1 million deaths due to chronic hepatitis type B (CHB), liver cirrhosis and HBV-induced hepatocellular carcinoma (HCC) [2]. In addition to the overt infection, persistent occult HBV infection (OBI), detectable by the high sensitivity HBV DNA testing, occurs at estimated rates of at least ten-fold greater than that of clinically apparent infection [3–5]. Among viruses belonging to this group, infection with woodchuck hepatitis virus (WHV) of northeastern American woodchucks (*Marmota monax*) shows the greatest virologic, pathogenetic and disease progression similarities to human infection [3,6–9]. This model reproduces with a high accuracy HBV biology, replication cycle, tissue tropism, immune mechanisms of liver injury and its resolution or progression to CHB. Similar to HBV, WHV is a very powerful oncogene providing a natural occurring model for studies on HBV oncogenesis, HCC diagnosis and therapy [3,7–11]. This model has also been successfully utilized for discovery and pre-clinical evaluations of antivirals, immunotherapies and preventive strategies against HBV infection [8,12–14].

Although HBV and WHV are hepatotropic, both also infect the immune system, a property termed as lymphotropism [15–18]. The accumulated data demonstrated their ability to infect immune cells from the earliest stages of infection and to establish replication persisting throughout the hosts’ lifespan [17]. Application of high sensitivity nucleic acid detection documented productive HBV and WHV replication in circulating and lymphatic organ-resident immune cells by identifying their genomes and replicative intermediates, including covalently closed circular DNA (cccDNA) and mRNAs, as well as proteins using immunocytometric techniques [17]. Infectivity and the pathogenic competence of HBV and WHV derived from immune cells were verified by challenging virus-susceptible animals, infection of cultured cells, and by infections of newly transplanted healthy livers by HBV carried by circulating immune cells [17,19–31]. The most robust evidence came from documenting WHV ability to initiate infection restricted to the immune system by trace virus amounts (≤1,000 virions) in adult animals and in offspring born to mothers with resolved WHV hepatitis [16,17,32,33]. More evidence came from identification of HBV DNA and WHV DNA integrations into immune cell genomes, which is a persuasive indicator of virion entry, uncoating and release of genomic DNA that almost immediately fuses with cellular DNA damaged by virus-triggered oxidative stress [33–37]. The lymphotropic nature of HBV and WHV follows characteristics of other non-cytopathic viral pathogens establishing persistent infections [17]. Their ability to infect immune cells was found to be essential to viral persistence and the development of chronic disease. Nonetheless, the role of the gut-associated lymphatic tissue (GALT), which constitutes the largest part (∼70%) of the mammalian immune system, was rarely investigated as the site of these viruses’ occurrence and replication, with exception of simian immunodeficiency virus (SIV) and human immunodeficiency virus (HIV) type 1 [38–40]. In this respect, a pathogenic role of HBV in the development of ulcerative colitis, a chronic inflammatory disease of the gut, has recently been proposed when biopsies of the intestinal mucosa from treatment naïve patients were investigated [41].

The primary focus of the current work was to determine whether woodchuck intestinal GALT is a reservoir of WHV and the site of its persistent replication. The data acquired prompted further examinations into the susceptibility of WHV residing in the intestinal mucosa lymphocytes to upregulation in response to extracellular mitogenic stimuli. As background, the small intestine mucosa is multilayered tissue containing several types of immune cells, including T and B lymphocytes, macrophages, and dendritic cells [42–44]. Some of the lymphocytes are scattered throughout the intestine epithelium lining, while others are dispersed in the underlying loose connective tissue, termed lamina propria, or are organized in Peyer’s patches and less defined single follicular structures. To investigate WHV presence, tissue fragments of small intestine and subpopulations of T cells from the intestinal mucosa were investigated. Briefly, intestinal intraepithelial T cells (IELs) reside in the epithelial layer and represent one of the most numerous T cell populations in the body’s immune system [42–44]. Their majority are unconventional IELs that are γδ T cells displaying the CD3+/CD8+/CD4- phenotype, α_E_:β_7_ integrin (CD103), cytotoxic effector activity, and the state of perpetual activation [42]. They constitute the first line of defense against pathogens invading *via* the gut and provide long-lived cytotoxic immune cell memory. A minority of IELs are classical CD3+/CD4+ or CD3+/CD8+ T cells that carry αβ receptor and mainly function as tissue-resident memory T cells. Lamina propria lymphocytes (LPLs) are CD3+/CD4+ αβ T cells displaying α_4_:β_7_ integrin (alpha-4 integrin or CD49d). They help B cells generate antibodies, maintain immunotolerance and prevent severe autoimmune reactions [44,45]. As mentioned, Peyer’s patches are located in the lamina propria and protrude to the intestinal lumen. They endocytose a particulate matter and shuttle antigens to sites of lymphocyte priming [46]. Peyer’s patch lymphocytes (PPLs) are located in the peripheral zones of follicles containing B cells. These are CD3+/CD4+ αβ T cells functioning as helper T cells, although they may secrete tolerogenic cytokines upon exposure to food allergens. Hence, the T cells examined in this study originated from different locations within the woodchuck intestinal mucosa and diverged phenotypically and functionally to different degrees.

## Materials and Methods

### Animals and categories of infection and hepatitis

Healthy animals, either born to healthy mothers or trapped, were confirmed to be WHV-negative by testing for serum WHV surface antigen (WHsAg) (a HBsAg equivalent in HBV infection), antibodies to WHV core antigen (anti-WHc) (an anti-HBc counterpart in HBV infection) and WHV DNA by high-sensitivity polymerase chain reaction (PCR)-based assays, as reported [14,16,26]. WHV-naïve adult animals and newborns born to healthy dams were housed in the Woodchuck Viral Hepatitis Research Facility (WHRF) at the Health Science Center, Memorial University, St. John’s, Newfoundland and Labrador, Canada and injected respectively either intravenously *(i.v.)* or intraperitoneally *(i.p.)* with WHV doses ≥1 x 10^6^ DNase-digestion-protected virions [8,47]. They established serologically overt infection accompanied by acute hepatitis (AH) and were serum positive for WHsAg and anti-WHc, exhibited biochemical indicators of liver injury, and molecular markers of WHV replication in both the liver, peripheral blood mononuclear cells (PBMCs) and lymphatic organs [8,48]. The clearance of serum WHsAg and the appearance of antibodies to WHsAg (anti-WHs) (an anti-HBs counterpart in HBV infection) coincided with spontaneous resolution of AH referred to as self-limited AH or SLAH, like in humans. SLAH is normally followed by an asymptomatic persistence of viral DNA and anti-WHc positivity, traces of virus replication in the liver and the immune system, minimal to moderate intermittent liver necroinflammation, and the development of HCC in about one-fifth of animals [8,16,26]. This persistent infection form has been designated as secondary occult infection (SOI) [3,8,26,33]. Like in HBV-infected humans, the persistence of WHsAg in serum for longer than 6 months post-infection (p.i.) is a serological hallmark of established chronic hepatitis (CH). WHV CH coincides with histologically protracted liver necroinflammation, augmented virus replication in the liver, PBMCs, and organs of the immune system, and frequent (90-95%) advancement to HCC [8,48]. In addition to the local supply of animals, adult woodchucks with CH were acquired from Northeastern Wildlife (Harrison, Idaho, USA). Also, woodchucks injected with ≤1 x 10^3^ virions, developing a seronegative infection in the absence of hepatitis, termed as primary occult infection (POI), were included in the study. This asymptomatic virus carriage occurs in the absence of WHsAg, anti-WHc and anti-WHs, but low levels of WHV DNA (typically ≤1 x 10^2^ copies also called virus genome equivalents or vge/μg or mL) and genome replication intermediates are detectable in PBMCs and lymphoid organs, and with time could also occur in the liver [16,26,33]. As in WHV SOI, HCC develops in about 20% of animals with POI [8,26,33].

In addition to molecular markers of WHV infection and biochemical indicators of liver injury, histological examination of liver tissue obtained at necropsy served to confirm the status of liver disease or its absence, as reported [8,26,33].

Animal maintenance protocols and methods were approved and performed in compliance with the Institutional Animal Care Committee at Memorial University of Newfoundland that follows the guidelines and is accredited by the Canadian Council on Animal Care in Science. The approved protocol identification numbers: 13-159-M.

### Samples investigated

Woodchuck necropsy livers, spleens, small intestines and PBMCs samples were the primary focus of our investigations. For small intestine, approximately one-centimeter-long fragments were vigorously washed in ice-cold sterile phosphate-buffered saline, pH 7.4 (PBS) to remove the gut content. Then, about 1.5 cubic millimeter samples of intestine, hepatic and splenic tissues were frozen and stored in liquid nitrogen for subsequent nucleic acid isolations. Intestinal lymphocytes were isolated immediately after retrieval at necropsy as indicated below. Woodchuck and, for some experiments, human PBMC were isolated from ethylenediaminetetraacetic acid (EDTA)-treated blood by density gradient centrifugation on Ficoll-Paque Plus (Amersham Pharmacia Biotech AB, Uppsala, Sweden), as reported [33,47]. The cells were depleted of residual erythrocytes with ammonium-chloride-potassium (ACK) (Invitrogen Life Technologies, Burlington, Ontario, Canada) washed with PBS with 1 mM EDTA (PBS/EDTA). Their viability normally exceeded 98%, as determined by trypan blue dye exclusion and a Countess automated cell counter (Invitrogen). The cells were suspended in heat-inactivated fetal calf serum (FCS) (Invitrogen) containing 10% dimethyl sulfoxide (DMSO) (Thermo Fisher Scientific, Nepan, Ontario, Canada) (FCS/DS), stepwise cooled, frozen at -80 °C, and stored in liquid nitrogen before use.

Samples from 13 animals with WHV CH, 18 with experimental SOI, 4 with experimentally induced POI, and 6 healthy WHV-naïve woodchucks were investigated (**Table 1**). Since one of the main aims was to assess whether the woodchuck intestine is the long-term reservoir of hepadnavirus, WHV infection was followed throughout the animals’ lifespan. **Table 1** provides data on the duration of WHV infection prior to acquisition of the samples from each study group and overall numbers of the intestinal tissue samples obtained at necropsy and the lymphocyte isolates examined. Animals were euthanized by intramuscular injections with overdoses of ketamine (1.5 -3.0 mL) and xylazine (0.4 -0.6 mL) per animal depending on a given animal weight, drug tolerance, and overall health.

**Table 1.** WHV detection in small intestines, subtypes of intestinal lymphocytes and PBMC from woodchucks with chronic WHV hepatitis and secondary (seropositive) or primary (seronegative) occult WHV infection.

| Infection category/ Follow-up of infection (mo)<sup>a</sup> | Total number of animals | Small intestine | IELs | LPLs | PPLs | PBMCs |
|---|---|---|---|---|---|---|
| *CH (serum WHsAg positive, anti-WHc positive, WHV DNA high)* |  |  |  |  |  |  |
| 7 - 12 | 4 | 4/4 | 2/2 | 1/1 | 0/1 | 4/4 |
| 13 - 48 | 9 | 9/9 | 3/3 | 3/3 | 1/1 | 5/5 |
| WHV positive/Tested (%) | 13 | 13/13 (100%) | 5/5 (100%) | 4/4 (100%) | 1/2 (50%) | 9/9 (100%) |
| WHV DNA range (vge/µg) | na | 10<sup>2</sup>-10<sup>5</sup> | 10 - 10<sup>3</sup> | ≤10 - 10<sup>3</sup> | 10 - 10<sup>2</sup> | 10<sup>2</sup>-10<sup>4</sup> |
| *SOI (serum WHsAg negative, anti-WHc positive, WHV DNA low)* |  |  |  |  |  |  |
| 4 - 12 | 11 | 11/11 | 7/8 | 3/6 | 3/4 | 10/16 |
| 13 - 68 | 7 | 7/7 | 3/10 | 1/2 | 2/2 | 6/7 |
| WHV positive/Tested (%) | 18 | 18/18 (100%) | 10/18 (55.5%) | 4/8 (50%) | 5/6 (83.3%) | 16/18 (88.9%) |
| WHV DNA range (vge/µg) | na | ≤10 -10<sup>3</sup> | ≤10 -10<sup>3</sup> | ≤10 -10<sup>2</sup> | ≤10 -10<sup>3</sup> | ≤10 -10<sup>4</sup> |
| *POI (serum WHsAg negative, anti-WHc negative, WHV DNA low)* |  |  |  |  |  |  |
| 36 | 1 | 0/1 | 1/1 | na | na | 1/1 |
| 66 | 3 | 1/3 | 3/3 | 2/3 | 0/2 | 3/3 |
| WHV positive/Tested (%) | 4 | 1/4 (25%) | 4/4 (100%) | 2/3 (66.7%) | 0/2 (0%) | 4/4 (100%) |
| WHV DNA range (vge/µg) | na | ≤10 | ≤10 -10<sup>2</sup> | <10 -10<sup>3</sup> | nd | ≤10 -10<sup>2</sup> |
| WHV positive/Overall tested (%) | 35/35 (100%) | 32/35 (91.4%) | 19/27 (70.4%) | 10/15 (66.7%) | 6/10 (60%) | 29/31 (93.5%) |

*Abbreviations:* IELs, intraepthelial lymphocytes; LPLs, lamina propria lymphocytes; PPLs, Payer's patch lymphocytes; PBMCs, peripheral blood mononuclear cells; CH, chronic hepatitis; SOI, secondary occult infection; POI, primary occult infection; vge/µg, virus genome equivalents per µg of total DNA; mo, months; na, not applicable; nd, not detected.
<sup>a</sup> The time period in months between inoculation with WHV or the beginning of observation of the wild-caught animals with CH and collection of small intestine and other samples at necropsy.

### Isolation of the gut-associated lymphocytes

The initial focus was to assess whether WHV and its replication can be detected in the whole small intestine tissue and in the IEL isolates because of the cells’ most unrestricted contact with gut contents and the possibility that this may affect WHV expression, if virus resides in these cells. Subsequently, LPLs and PPLs were isolated to more comprehensively assess the range of the GALT WHV reservoir. At first, the protocol used for isolation of IELs alone from the rat small intestine was adopted to purify woodchuck IELs [49]. The cells were isolated from approximately 20-cm intestine fragments, suspended at about 1 x 10^7^ cells/mL in FCS/DS, stepwise frozen, and stored in liquid nitrogen. Then, sequential isolation of lymphocytes from different locations within intestine mucosa was performed by adapting the approach established for the feline small intestine [50]. Briefly, after dissection of connective and fat tissues and gentle squeezing out intestine content, about 30-cm length of the small intestine was removed and placed in a large Petri dish on ice with ice-cold PBS with 5% FCS (PBS/FCS). Peyer’s patches were dissected where visible and processed separately. The intestine was open longitudinally, cut into about 0.5-cm lengths that were washed with a few changes of cold PBS/FCS. These fragments and the retrieved Peyer’s patches were separately placed in the prewarmed calcium- and magnesium-free Hanks balanced salt solution (HBSS) (Invitrogen) with 20% FCS, 2 mM EDTA and 2 mM dithiothreitol (DTT) (Life Technologies, Burlington, Ontario, Canada) and incubated with agitation for 30 min at 37 °C in an orbital incubator. The suspensions were strained to separate tissue leftovers, and the supernatants were centrifuged at 400 x *g* for 15 min at 16 °C. The resulting cell pellets were saved for purification of IELs or PPLs, while the tissue leftovers were used to isolate LPLs. The crude IEL and PPL isolates were separately resuspended in 30% Percoll (Cytiva, Montreal, Quebec, Canada], gently vortexed, overlayered on 70% Percoll, and centrifuged for 30 min at 400 x *g* in room temperature. IELs and PPLs were collected at different gradient interfaces, and washed twice with cold HBSS with 5% FCS and 1 mM EDTA (HBSS/FCS/EDTA). For LPLs’ isolation, the tissue leftovers depleted as much as feasible of PPLs and IELs were suspended in HBSS/FCS/EDTA, gently pressed through a fine sieve and digested twice with 0.5 U/mL of Dispase I (Sigma-Aldrich Canada Ltd., Oakville, Ontario, Canada), each time for 90 min at 37°C with agitation. Finally, the pelleted cells were suspended in 44% Percoll, layered onto 50%/67% Percoll, and centrifuged for 30 min at 400 x *g* at room temperature. The LPLs were collected at both interfaces and washed twice with HBSS/FCS/EDTA. All final lymphocyte preparations were suspended in HBSS/FCS/EDTA. The cells were counted, suspended in FCS/DS at approximately 1 x 10^7^ cells/mL and used for experimentation immediately or were stepwise frozen and stored in a liquid nitrogen. Specific numbers of different lymphocytic isolates from intestines of WHV-infected animals with CH, SOI or POI examined in this study are shown in **Tables 1** and **2**. Intestinal lymphocytes from six WHV-naive healthy woodchucks served as negative controls.

**Table 2.** Detection of WHV genome and its replication intermediates in small intestines and subsets of intestine mucosal lymphocytes in different forms of WHV infection.

| Category of infection/ Compartment | Positive/Tested (%) |  |  |
|  | WHV DNA | WHV cccDNA | WHV RNA |
|---|---|---|---|
| *Overt WHV infection with CH* |  |  |  |
| Intestine | 13/13 (100%) | 11/13 (84.6%) | nt |
| IELs | 5/5 (100%) | 4/4 (100%) | 4/4 (100%) |
| LPLs | 4/4 (100%) | 2/3 (66.7%) | 2/2 (100%) |
| PPLs | 2/2 (100%) | 1/2 (50%) | nt |
| *Secondary occult WHV infection (SOI)* |  |  |  |
| Intestine | 18/18 (100%) | 5/17 (29.4%) | 7/7 (100%) |
| IELs | 10/18 (55.5%) | 7/18 (38.9%) | 12/18 (68.8%) |
| LPLs | 4/8 (50%) | 2/3 (66.7%) | nt |
| PPLs | 5/6 (83.3%) | na | na |
| *Primary occult WHV infection (POI)* |  |  |  |
| Intestine | 1/4 (25%) | 0/4 (0%) | 1/4 (25%) |
| IELs | 4/4 (100%) | 1/4 (25%) | 2/4 (50%) |
| LPLs | 2/3 (66.7%) | 1/2 (50%) | nt |
| PPLs | 0/2 (0%) | nt | nt |

*Abbreviations:* IELs, intraepithelial lymphocytes; LPLs, lamina propria lymphocytes; PPLs, Payer's paches lymphocytes; CH, chronic hepatitis; SOI, secondary occult infection; POI, primary occult infection; nt, not tested; na, not available.

### Identification of woodchuck α_E_:β_7_ and α_4_:β_7_ integrins

The isolated woodchuck IELs and LPLs were stained with antibodies recognizing woodchuck CD3, CD4 and α_E_:β_7_ (anti-CD103). For this purpose, 1 x 10^5^ cells per reaction were fixed with 4% buffered paraformaldehyde, permeabilized with 0.1% saponin, and stained with rabbit anti-human CD3 epsilon (DAKO Denmark A/S, Glastrup, Denmark) followed by goat anti-rabbit IgG conjugated with Cy5 (Thermo Fisher Scientific) and with peridinin chlorophyll protein (PerCP)-labelled mouse anti-human CD4 (clone L200) (BD Biosciences, Frankling Lake, New Jersey, USA) [14]. Samples of IELs and LPLs were also stained with fluorescein isothiocyanate (FITC)-labelled rabbit anti-human CD103 (Biorbyt Ltd., Cambridge, United Kingdom), which cross-reactivity with woodchuck cells was established during this study. The matched immunoglobulin isotype (FITC-conjugated rabbit anti-IgG; Biorybyt) served as a control. Data were acquired with FACS Star-Plus flow cytometer (Becton Dickinson, Palo Alto, Calif.) and their analysis carried out with FlowJo v10 software (Beckman Coulter). The gating strategy involved exclusion of cellular debris and doublet cells by forward versus side scatter analysis, as reported [14,51].

To further ascertain that the isolated woodchuck gut lymphocytes displayed markers characterizing IELs and LPLs, partial sequences of woodchuck α_E_:β_7_ integrin, which is essentially displayed by IELs, and α_4_:β_7_ integrin, which occurs on LPLs and IELs, were identified. In this regard, primers recognizing woodchuck α_E_:β_7_ were designed based on the 185-bp region of the high compatibility found between human and mouse sequences, while primers for woodchuck α_4_:β_7_ were based on the 322-bp high homology region identified in human, cat and bovine sequences. Oligonucleotide primers 5’-TCA CTG TGA CTG TCA CCA CTT CC and 5’-CCA AAG TTC TCC CCA ATG TA were used for amplification of the woodchuck-specific α_E_:β_7_ sequence, while 5’-GCA TCA TGT CAA GCT GGA ATA TC and 5’-CCA AGC TTT TAC CTT TCA TTT C to amplify α_4_:β_7_. Thus, RNA extracted from healthy woodchuck IELs, LPLs and from whole small intestine tissue was amplified by reverse transcription-PCR (RT-PCR) and the bands of the expected molecular sizes given by IELs and LPLs were cloned, excised and sequenced [33,34]. Alignment of the woodchuck 185-bp α_E_:β_7_ fragment showed 65%-85% sequence homology with the human, cat, horse and bull sequences, whereas the 322-bp woodchuck α_4_:β_7_ sequence displayed 81%-90% homology with the respective sequences from human and mouse.

### Validation of intracellular origin of WHV in the isolated IELs

IELs isolated from two randomly selected animals with serum WHsAg-positive CH were subjected to enzymatic digestions prior to nucleic acid extractions to remove WHV DNA fragments or virions potentially adhered to their surface to ascertain the intracellular origin of WHV signals detected. The protocol included a sequential digestion with DNAase, trypsin and DNAase, as was established and applied in the previous studies [16,23,27–29]. It has been verified that the treated lymphomononuclear cells remained morphologically intact and that both the intracellularly carried and the released during culture extracellular virus remained infectious to WHV-naïve woodchucks and woodchuck hepatocytes and lymphomononuclear cells *in vitro* [27–29]. Briefly, about 1 x 10^7^ IELs were thawed on ice, washed twice with 0.25% Tween 20 in PBS by centrifugation at 400 × *g* for 5 min. The resulting cell pellet was resuspended in 900 μL of PBS and supplemented with 100 μL of 10 X DNase buffer containing 500 mM MgCl_2_ in 100 mM Tris-HCl buffer (pH 8.0) and 10 μL of 1 mg/mL DNase I (activity 2 U/μg; type IV from bovine pancreas) (Sigma-Aldrich) and incubated for 30 min at 37°C. After digestion, 10 μL of 100 mM CaCl_2_ and 10 μL of 10 mg/mL trypsin (type IX from bovine pancreas; activity 7.3 U/μg) (Sigma-Aldrich) were added and cells were kept on ice for 30 min. The reaction was terminated with 20 μL of trypsin inhibitor (10 μg/mL; type II-O from chicken egg white) (Sigma-Aldrich). In the next step, DNase treatment was repeated as above to eliminate the possibly of virions and any virus DNA fragments either released and reattached to the cell surface. Finally, the cells were washed twice with PBS/EDTA and DNA extracted. In parallel, enzymatically untreated IELs were similarly processed and their DNA used to assess HBV DNA and WHV cccDNA in the treated and untreated cells.

### Inoculation of naïve woodchucks with the IELs-derived WHV

Approximately 1 x 10^7^ IELs from two randomly selected animals with WHV CH, *i.e.,* Wc.I-F/CH and Wc.J-F/CH (see **Figure 5**), were separately treated with DNAase-trypsin-DNAase, washed, suspended in 5 mL of HBSS supplemented with 5% FCS and cultured for 72 h at 37 °C. Their culture supernatants were collected and ultracentrifuged at 200,000 x *g* for 18 h at 4 °C in a Beckmann SW50.1 rotor (Beckman Instruments Inc., Palo Alto, CA, USA). The pellets were resuspended in one mL of sterile PBS and a 100-µL sample of each was used for DNA extraction and determination of WHV DNA content by real-time quantitative PCR (qPCR). The IELs’ culture supernatant from Cw.I-F/CH contained in total ∼5 x 10^2^ WHV vge, while 100-µL of the IELs’ supernatant form Cw.J-F/CH was seemingly virus nonreactive. The remaining 900 µL of each preparation was *i.v.* injected into two WHV-naïve healthy woodchucks, Wc.E-F/H and Wc.F-F/H. Serum and PBMC samples were collected prior to inoculation, weekly for up to 10 weeks p.i., and then biweekly until necropsy at week 20 p.i. Liver biopsies were obtained prior to infection and at 6 weeks p.i. Animals were tested for serum WHsAg and anti-WHc, and WHV DNA content was determined in sera, PBMCs, liver biopsies during follow-up, and in sera, PBMCs, liver and lymphatic organ samples collected at necropsy by qPCR.

### Stimulation of WHV transcription in intestinal lymphocytes

Approximately 1 x 10^7^ IELs, LPLs or PBMCs isolated from three WHsAg-positive animals with CH were thawed on ice and washed in cold HBSS. About 5 x 10^6^ cells was suspended in 5-mL of RPMI 1640 medium (Invitrogen) with 10% heat-inactivated FCS containing 2 mM glutamine, 50 IU/mL penicillin, 5 µg/mL streptomycin, and 0.1 mM nonessential amino acids. The culture medium was supplemented with 5 µg/mL phytohaemagglutinin (PHA) (ICN Biomedicals Inc., Aurora, Ohio, USA), 5 µg/mL pokeweed mitogen (PWM) (Sigma-Aldrich) and recombinant woodchuck interleukin-2 (1:500 dilution) [52], designated as a PHA/PWM/IL2 cocktail, and cultured for 72 hours at 37°C, as reported [32,53,54]. In parallel, comparable numbers of non-stimulated cells from the same isolations were subjected to the same culture conditions and served as WHV expression controls. After a 72-hour culture, cells were washed with HBSS, pelleted and subjected to DNAase-trypsin-DNAase treatment. RNA was extracted from the final cell pellets, reverse transcribed, and cDNA from 200 ng RNA per reaction was quantified in triplicate by qPCR. The data were normalized to β-actin expression and presented as the average of technical triplicates per µg of total RNA.

### WHV DNA, cccDNA and RNA detections

DNA from liver, spleen, small intestine, as well as from PBMCs and intestinal lymphocytes was extracted by a classical proteinase K-phenol-chloroform method [26,32]. WHV DNA was assessed by direct (dPCR) and, if negative, by nested PCR (nPCR) using primers specific to WHV core (C) and X genes, and conditions reported before [16,23,32]. To verify specificity of the HBV signals and to augment their detection, nucleic acid hybridization (NAH) with a WHV-specific probe containing full-length recombinant WHV DNA (rWHV DNA) was routinely used [26,33]. The estimated sensitivity of nPCR coupled with NAH (nPCR/NAH) was between 5 and 10 vge/mL of serum or plasma or per µg of total DNA. For nPCR/NAH detecting WHV cccDNA (sensitivity ∼10^2^ copies/µg total DNA), enzymatic treatment, primers and conditions previously reported were applied [26,33,55,56]. For detection of WHV RNA, RNA was extracted with Trizol (Invitrogen), treated with DNAase (Sigma-Aldrich), reversely transcribed, and detected by RT-nPCR/NAH (sensitivity ≤ 10 copies/µg of total RNA), as reported [26,33,55]. In PCR assays evaluating WHV DNA, WHV cccDNA or WHV RNA, mock extractions, contamination controls, and nucleic acid preparations from WHV-positive woodchucks or rWHV DNA were included as specificity and contamination controls [26,33,55]. In selected experiments, WHV DNA and RNA were quantified by qPCR (sensitivity, 10-10^2^ copies/mL or per µg of total DNA or RNA) using WHV C and X gene specific primers, as reported [33].

## Results

### Woodchuck intestine lymphocytes express markers specifying their individual subsets

Flow cytometry analysis of IELs isolated from healthy animals after staining with antibodies against CD3 and CD4 showed that 88.8% of the cells were CD3+ while being CD4- T cells (**Figure 1a**). Considering that the majority of IELs have CD3+CD8+CD4- phenotype, this indicated a high purity of the IELs recovered. However, demonstration of IELs’ CD8 specificity was not feasible because antibodies explicitly recognizing woodchuck CD8 are not available [14]. The isolated woodchuck LPLs and PPLs showed typical of these cells CD3+/CD4+ phenotype. Staining of IELs and LPLs with cross-reactive anti-CD103 confirmed the presence of α_E_:β_7_ integrin on IELs, which is distinctively displayed on this lymphocyte subset [42] (**Figure 1b**). In addition, amplification of α_E_:β_7_ and α_4_:β_7_ DNA sequences with woodchuck-specific primers verified each integrin’s expression in the IEL and LPL isolates (**Figure 1c** and **Supplementary Figure 2**). In this regard, serial 10-fold dilutions of the cloned woodchuck α_E_:β_7_ and α_4_:β_7_ DNA fragments indicated that both integrin were detectable at ∼10 copies/reaction (**Figure 1c**). When RNA from IELs, LPLs and total intestinal tissue was amplified by RT-PCR, the α_E_:β_7_ signal was detected in IELs only, whereas α_4_:β_7_ expression was, as expected, less restricted and displayed by total intestine tissue (**Figure 1c**). Overall, the results showed that the previously validated protocol was appropriate for isolation of the gut lymphocytes from woodchucks and confirmed the expected cell surface markers on woodchuck LELs and LPLs.

**Figure 1.**
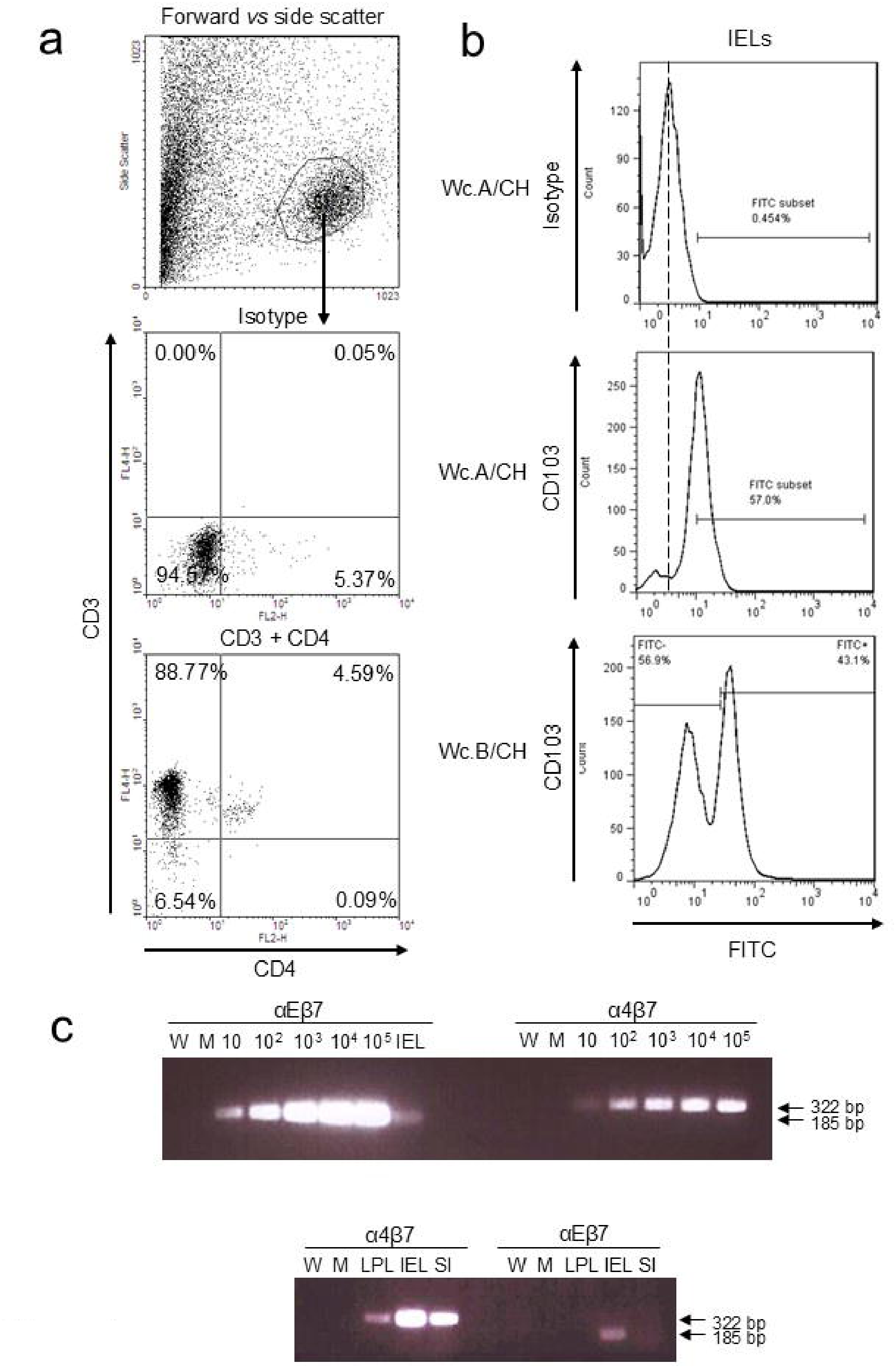
Immune profiles of woodchuck intraepithelial lymphocytes (IELs). **(a)** Identification of IELs’ CD3+/CD4- phenotype. IELs from a healthy animal were stained with cross-reactive anti-CD3 and anti-CD4 antibodies or with matched immunoglobulin (Ig) isotype as controls. Cells were gated to exclude cellular debris (upper panel) before gating on either isotype controls (middle panel) or CD3 and/or CD4 (bottom panel). Approximately 88% of cells were CD3+/CD4- (upper panel, upper left quadrant) consistent with the conventional IELs’ phenotype. The minority (4.6%) were CD3+/CD4+ cells that likely reflects the presence of minor IELs subpopulations displaying this phenotype (bottom panel, upper right quadrant). **(b)** Identification of α_E_:β_7_ integrin in woodchuck IELs. IELs from two animals with overt chronic WHV hepatitis were stained with anti-CD103 antibody or a matched Ig isotype control and analyzed by flow cytometry. Histograms show isotype control for Wc.A-F/CH animal in upper panel, while staining for α_E_:β_7_ integrin on the same IELs is shown in middle panel. In the bottom panel, the first peak corresponds to Ig isotype control and the second peak to α_E_:β_7_-positive IELs from Wc.B-M/CH. The horizontal line segments demark negative cells (FITC-) (bottom panel only) and α_E_:β_7_ integrin positive cells (FITC subset or FITC+ for upper or middle panel, respectively). Percentages of reactivity are shown above horizontal line segments in upper and middle panels or in left or right corner in bottom panel. **(c)** Expression of α_E_:β_7_ and α_4_:β_7_ integrin in woodchuck intestine lymphocytes and total small intestine tissue. The upper panel shows serial dilutions of the cloned woodchuck α_E_:β_7_ and α_4_:β_7_ plasmid DNA amplified by integrin-specific PCRs. The highest dilutions displaying amplification signals, corresponding to about 10 copies/reaction, were accepted as the limits of each integrin detection. The bottom panel shows α_4_:β_7_ and α_E_:β_7_ expression determined by integrin-specific RT-PCRs in LPLs and IELs and in total small intestine (SI) tissue from which the cells were isolated. Transcription of α_4_:β_7_ is apparent in both cell types and in the intestine, while that of α_E_:β_7_ was detected in IELs only. Amplification signals display the expected 185-bp band for α_E_:β_7_ and the 322-bp band for α_4_:β_7_. Water (W) instead of DNA or RNA and mock (M) extractions served as contamination controls.

### Detection of WHV and its replication in small intestine in overt and occult WHV infections

To recognize whether GALT of the small intestine is a site of WHV occurrence, DNA extracted from necropsy samples of livers, spleens and small intestines of an animal with SOI and two woodchucks with overt chronic infection accompanied by CH were examined for WHV DNA by direct or, if required, nested PCR/NAH. The results showed that intestines, livers and spleens from all three animals were WHV DNA positive, but samples from a healthy woodchuck were not WHC reactive (**Figure 2a**, **Table 1**). The estimated WHV loads were below 10^3^ vge/µg DNA in all three organs from SOI, while in those from CH ranged between 10^4^ and 10^6^ vge/µg DNA. This finding prompted assessment of WHV genome and its replicative intermediate cccDNA in the intestinal tissue from larger groups of animals with SOI (n = 5) followed for up to 68 mo p.i. and CH (n = 6) observed for up to 48 mo (**Table 1**). Also, intestines from 4 animals with POI followed for up to 66 mo p.i. was examined and one of them was WHV DNA reactive at the estimated 5-10 vge/μg DNA (**Table 1**). As exemplified in upper panel of **Figure 2b**, intestines from all animals with SOI and CH were WHV DNA positive and the same was found for the remaining woodchucks in these two study groups (**Table 1**). WHV DNA loads typically were between 5-10 and 100 vge/μg DNA in SOI animals, with exception of Cw.A-F/SOI in which ≥1 x 10^3^ vge/μg DNA was detected (**Figure 2b** upper panel), and ranged 10^2^-10^6^ vge/μg DNA in animals with CH (**Table 1**). In general, WHV DNA levels in intestines of CH animals were comparable to those in their PBMCs, and a 10-100-fold lower than those in their livers. Distinctively, WHV levels in intestines from SOI were similar to those in their livers and PBMCs (data not shown). In a singular animal with POI, which intestine was WHV DNA reactive, the liver was negative, and PBMCs displayed a 10-fold higher WHV load (**Table 1**). Considering WHV cccDNA expression, which detection had a 10-100-fold lower sensitivity than that of WHV DNA, intestines from SOI animals appeared to be WHV cccDNA nonreactive, while those from woodchucks with CH showed highly variable levels ranging from >10^3^-10^5^ copies/μg DNA when positive by dPCR/NAH to 10^2^-10^3^ copies/μg DNA when detectable by nPCR/NAH (**Figure 2b** bottom panel). The WHV DNA-positive intestine tissue from the woodchuck with POI was WHV cccDNA negative (**Table 2**). Intestines from healthy animals were WHV nonreactive. Taken together, the data showed that WHV was consistently detected in small intestines of animals with CH and SOI but not with POI, while WHV replication was demonstrable in animals with overt CH, but rarely in SOI or POI (see **Table 2**).

**Figure 2.**
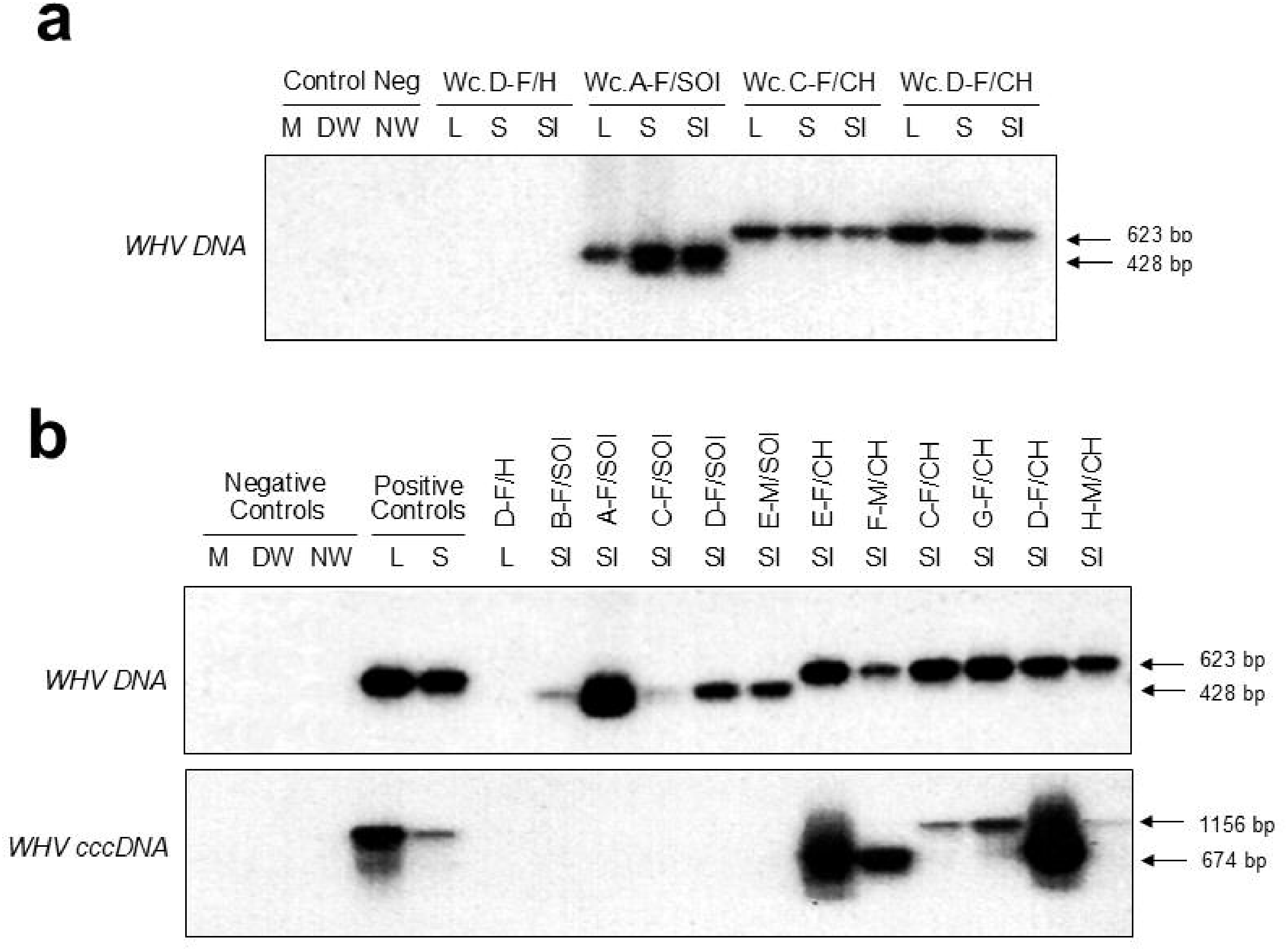
Detection of WHV DNA and WHV cccDNA in small intestines of woodchucks with secondary occult WHV infection (SOI) and overt WHV infection accompanied by chronic hepatitis (CH). **(a)** DNA samples from livers (L), spleens (S) and small intestines (SI) collected at necropsy from an animal with SOI that was followed for 63.5 months after injection with WHV (Wc.A-F/SOI) and from 2 animals with CH that were trapped in wild and followed for 48 months (Wc.C-F/CH) or 6 months (Wc.D-F/CH) before necropsy were amplified by direct or nested PCR with WHV C gene-specific primers and the resulting amplicons detected by NAH, as described in Materials and Methods. DNA from equivalent tissues collected from a healthy woodchuck (Wc.D-F/H) served as negative controls. **(b)** Detection of WHV DNA and cccDNA in small intestines of animals with SOI (n = 5) followed for 4 to 63.5 months after WHV *i.v.* injection and woodchucks with CH (n = 6) followed for 5 to 48 months before necropsy by direct or nested PCR/NAH with WHV C gene-specific primers. DNA samples from liver and spleen of an animal with confirmed WHV CH served as positive controls and DNA from liver of a healthy woodchuck (Wc.D-F/H) as a negative control. Contamination controls included water added to direct (DW) and nested (NW) reactions instead of tested DNA or cccDNA and a mock (M)-extracted sample. The positive WHV DNA amplification signals showed the expected 623-bp and 428-bp oligonucleotide fragments corresponding to direct and nested PCR products amplified with WHV C gene-specific primers, respectively. The bands with molecular weights of 1,156 bp and 674 bp relate to the WHV cccDNA signals detected by direct or nested PCR/NAH, respectively.

### Detection of WHV genome and its replication in intestinal lymphocytes

Subsets of the intestinal T lymphocytes isolated from woodchucks with CH, SOI or POI were examined for WHV DNA and WHV cccDNA, and for WHV mRNA in some cases. The results are summarized in **Tables 1** and **2**. Although variable numbers of T cell subset isolates were available for analysis from CH animals, all those tested demonstrated WHV DNA at the estimated levels between ≤10 and 10^3^ vge/µg DNA (**Table 1**). Also, 4/4 IEL and 2/3 LPL isolates from these woodchucks were WHV cccDNA positive and 4/4 IEL and 2/2 LPL isolates were WHV mRNA reactive (**Table 2**). As well, 1/2 PPL preparations tested for WHV cccDNA was positive.

The data on WHV genome and its cccDNA detections in the lymphocytic subsets from animals with SOI and POI are presented in **Tables 1** and **2**, and the selected findings are illustrated in **Figures 3**. Overall, WHV DNA was reactive in 10/18 (55.5%) of IEL isolates from SOI and in 4/4 (100%) from POI at the levels ≤10-10^3^ vge/µg DNA and ≤10-10^2^ vge/µg DNA, respectively (**Table 1**). WHV cccDNA was detected in 7/18 (38.9%) IEL preparations from SOI and in 1/4 from POI animals (**Table 2**). WHV mRNA expression was found in 12/18 (66.7%) of IEL isolates form SOI and 2/4 from POI (**Table 2**). Regarding LPLs, 4/8 (50%) preparations tested from SOI and 2/3 (66.7%) from POI were WHV DNA positive, and 2/3 (66.7%) from SOI and 1/2 from POI reactive for WHV cccDNA (**Table 2**). Among PPL isolates, 5/6 (83.3%) derived from animals with SOI were WHV positive, while none of the two with POI tested was reactive (**Table 2**). As shown in **Figure 3**, WHV was clearly detectable in small intestine and mucosal T cell subsets, as well as at other known sites of WHV occurrence, in animals with SOI and POI. The amplification signals in samples from two randomly selected woodchucks with SOI, both followed for 19 mo p.i., showed WHV DNA in IELs and PPLs, but not in LPLs, and in PBMCs from one of them (**Figure 3a**). As expected, the liver and spleen samples were WHV positive. The identical panel of tissue and cell samples from two random animals with POI, in which infection lasted for 5.5 years after WHV injection, demonstrated a comparable, but not identical pattern of WHV DNA positivity as that seen in SOI animals (**Figure 3b**). As shown in the previous studies [8,32,33], liver often remains WHV negative during POI and this appeared to be the case in Wc.B-M/POI (**Figure 3b**). Interestingly, but not unexpectedly, while total intestine tissue was WHV reactive only in one of the animals with POI, WHV signal was detected in IELs from all four woodchucks with POI examined (**Table 2**), as shown for two of them in **Figure 3b**. In addition, while both IELs and LPLs were WHV DNA positive, PPLs from both POI animals were virus negative (**Figure 3b**). WHV cccDNA was detected in IELs collected from one and WHV mRNA in IELs from two animals with POI (**Table 2**).

**Figure 3.**
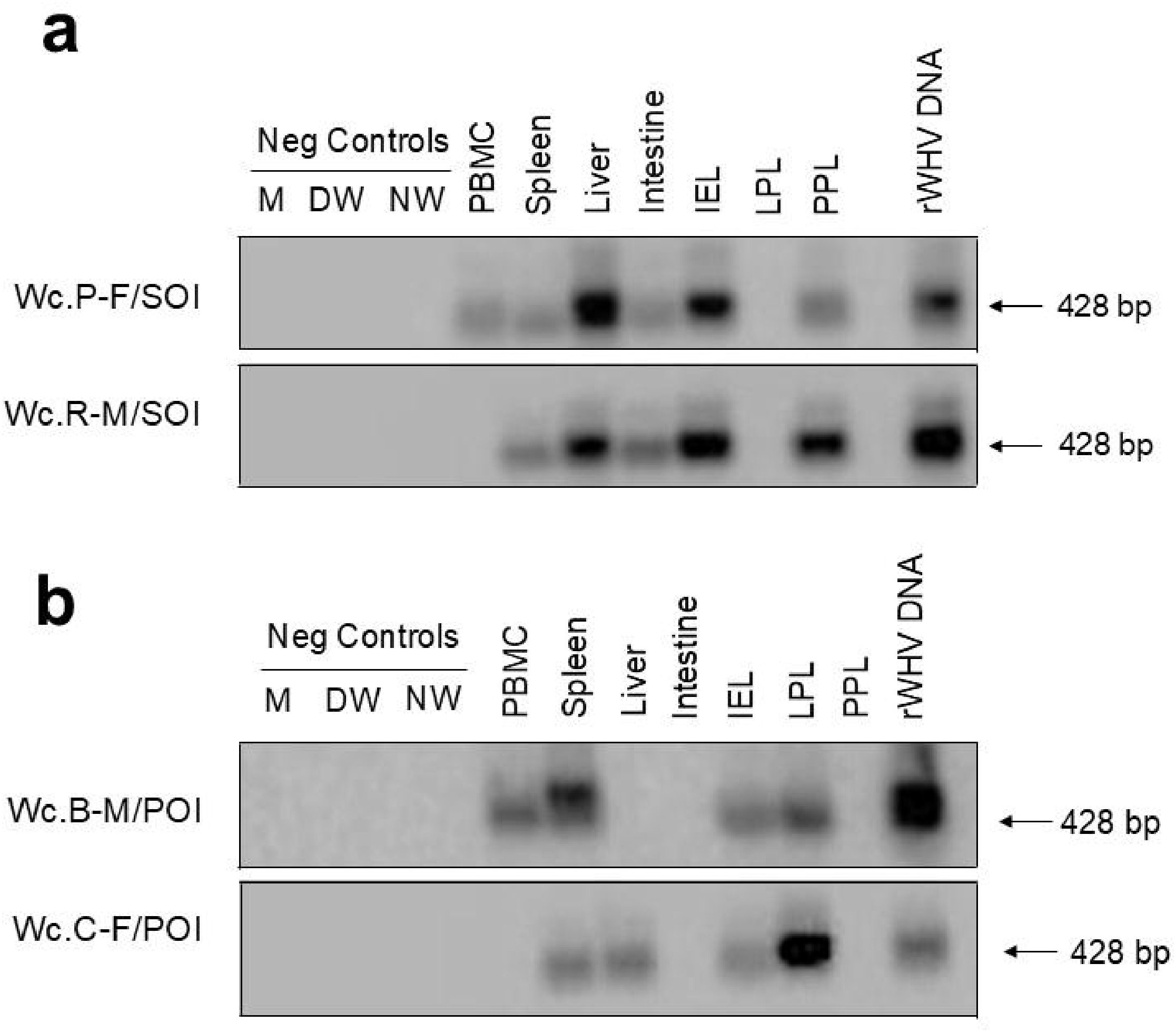
Detection of WHV DNA and WHV cccDNA in different subtypes of intestinal lymphocytes, small intestines and in other tissues known to support WHV infection obtained from woodchucks with secondary (SOI) or primary (POI) occult WHV infections. **(a)** WHV genome detection in IELs, LPLs and PPLs, and in PBMCs, spleens and livers collected at 17 months after WHV infection from 2 animals (Wc.P-F/SOI and Wc.R-M/SOI) with experimentally induced SOI. IELs and PPLs were WHV DNA positive, while LPLs WHV DNA negative in both animals. **(b)** Identification of WHV DNA in the same cells and organs shown in panel **a** which were acquired at 66 months post WHV infection from 2 woodchucks with POI (Wc.B-M/POI and Wc.C-F/POI). IELs and LPLs were WHV reactive, while intestines and PPLs negative in both animals. Recombinant complete WHV DNA (rWHV DNA) served as a positive control in all panels. The 428-bp and 674-bp bands correspond to sizes of WHV DNA amplified with WHV C gene-specific primers were obtained by nested PCR/NAH.

### Intracellular origin of WHV DNA and WHV cccDNA detectable in IELs

To ascertain whether WHV signals detected in IELs were truly intracellular and did not originate from virus DNA fragments possibly adhered to the cell surface, IELs from a woodchuck with CH were treated with DNAase/trypsin/DNAase or were left untreated but subjected to the same procedural steps before DNA extraction. Evaluation of WHV DNA showed amplification signals of comparable intensity in the enzymatically treated and untreated cells indicating that the combined DNAase and proteolytic digestion was without measurable effect on viral genome detection (**Figure 4** upper panel). Similarly, WHV cccDNA was readily detected in the treated cells confirming that virus replication occurred intracellularly (**Figure 4** bottom panel). These data ascertained the intracellular origin of both WHV genome and its replication intermediate in IELs isolated from a persistently infected animal.

**Figure 4.**
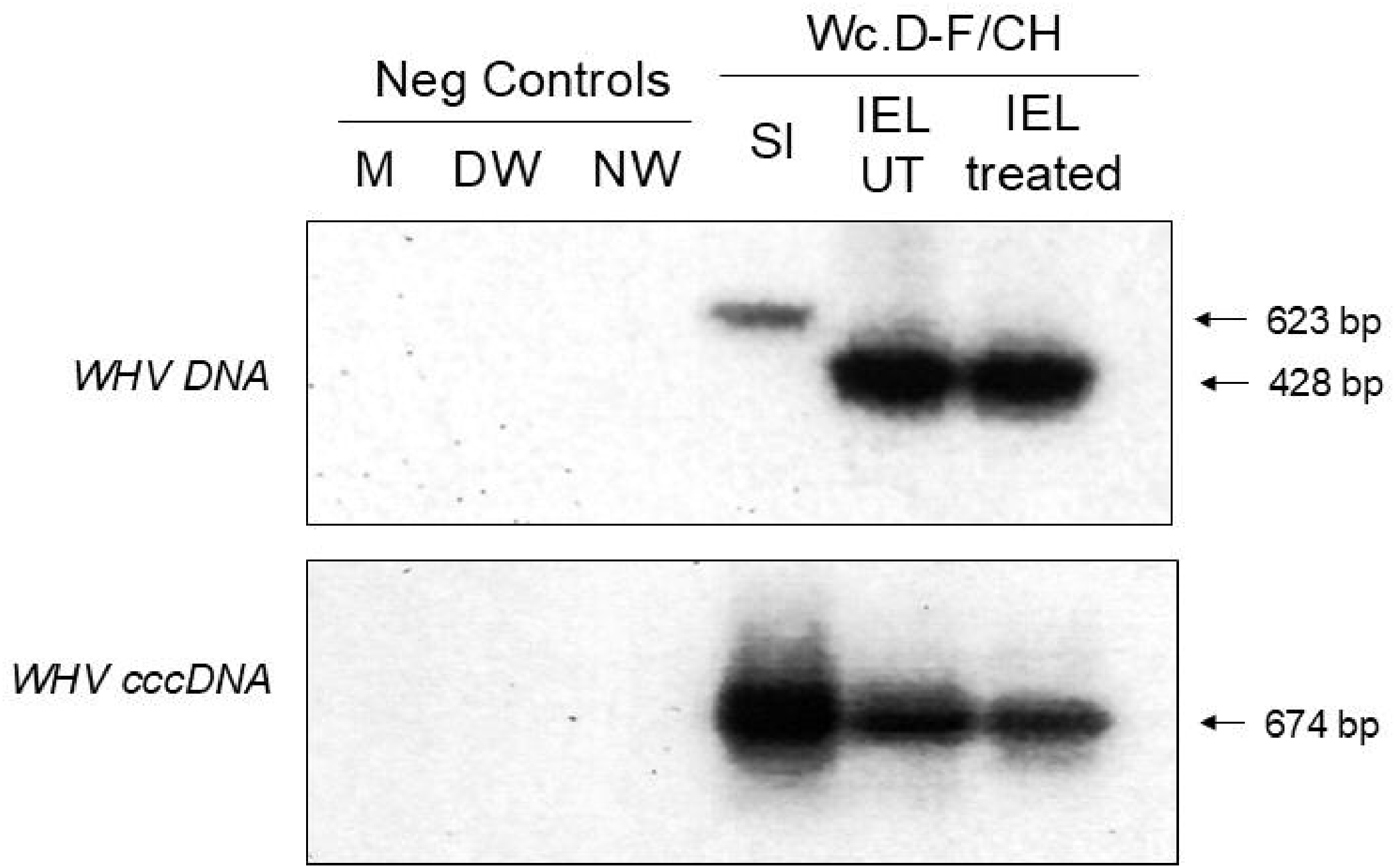
Verification of the intracellular origin of WHV DNA and WHV cccDNA detected in intestinal IELs isolated from a woodchuck with overt CH. IELs were either subjected or not to limited DNase-trypsin-DNase digestion prior to DNA extraction and evaluation of WHV DNA or WHV cccDNA presence. **(a)** Detection of WHV DNA in enzymatically untreated (UT) and treated IELs and in total small intestine (SI) tissue from which the cells originated. **(b)** Identification of WHW cccDNA expression in enzymatically untreated (UT) and enzymatically treated IELs and in similarly treated SI from which the lymphocytes were derived. Contamination and specificity controls were described in the legend to Figure 2. The positive signals showed the expected molecular sizes corresponding to amplicons of WHV DNA or WHV cccDNA obtained by direct or nested PCR/NAH, as explained in Figure 2.

### *In vivo* infectivity of the IELs-derived WHV

Two WHV-naive animals injected with supernatants from the DNAase/trypsin/DNAase treated and cultured IELs, which were isolated from two different woodchucks with overt CH, remained negative for serological markers of WHV infection during the 20-week follow-up after virus injection (**Figure 5**). However, WHV DNA became detectable in serum within 14 days p.i. and remained reactive at 10-10^2^ vge/mL for 6 weeks in Wc.E-F/H that was inoculated with supernatant from Wc.A/CH’s IELs. In addition, WHV DNA was identified in PBMCs at one-week p.i. at ∼2 x 10^2^ vge/µg DNA and in PBMCs (∼5 x 10^2^ vge/µg DNA) and bone marrow (∼9 x 10^2^ vge/µg DNA) acquired at necropsy of Wc.E-F/H (**Figure 5** upper panel). Regarding Wc.B/H injected with supernatant from Wc.B/CH’s IELs that appeared to be WHV DNA negative, the animal did not show evidence of WHV infection until necropsy when WHV DNA was detected in bone marrow and spleen at ∼9 x 10^2^ vge/µg DNA (**Figure 5** bottom panel). Liver biopsies obtained before inoculation with the supernatants and at 6 weeks p.i., as well as necropsy liver samples were WHV DNA negative in both animals. The above profiles of a seronegative negative but molecularly evident WHV infection restricted to the immune system are consistent with a diagnosis of WHV POI, as reported before and briefly recapitulated in the previous sections [8,16,17,33]. Therefore, the results demonstrated that biologically competent (infectious) WHV was released by IELs derived from chronically infected animals, although in small quantities.

**Figure 5.**
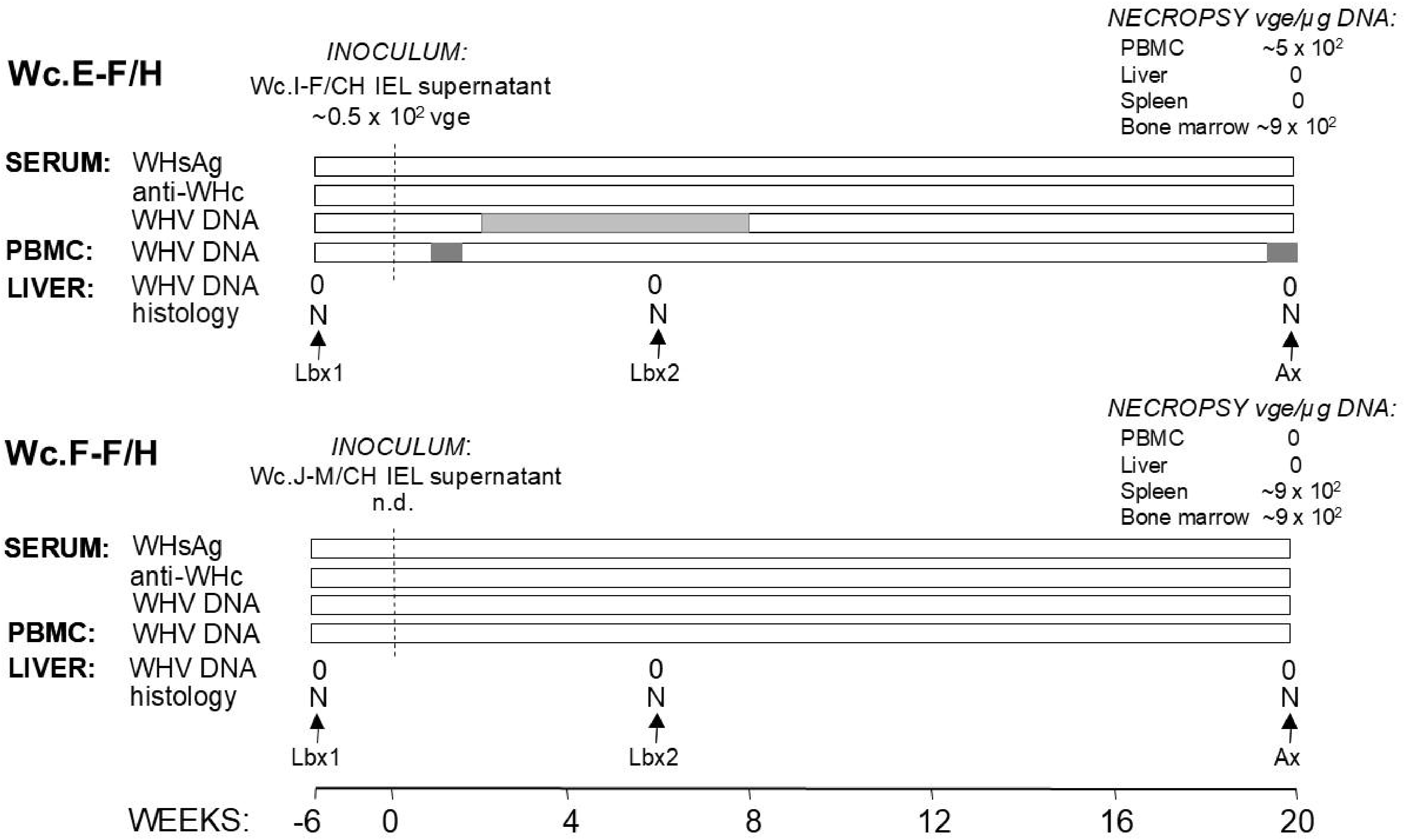
Profiles of WHV DNA detection in serum, PBMC, liver biopsies and in liver, spleen and bone marrow samples collected at necropsy from 2 initially WHV-naïve healthy woodchucks (Wc.E-F/H and Wc.F-F/H) that were injected with supernatants from DNAase-trypsin-DNAase-treated and then cultured IELs isolated from two serum WHsAg-positive animals with CH (Wc.I-F/CH and Wc.J-M/CH). Injection of IELs-derived supernatants is indicated by dotted lines (time 0). The estimated levels of WHV DNA detected in sera and PBMC are indicated: gray bar, 10 -100 vge/mL in sera and black bar, 100 -500 vge/μg DNA in PBMC. The solid black arrows indicated the time of acquisition of liver biopsies (Lbx). The absence of histologically apparent liver alterations was marked with N for normal.

### Upregulation of WHV expression in *ex vivo* stimulated intestinal lymphocytes

Mitogenic stimulation with a PHA/PWM/IL2 cocktail of IELs, LPLs and control PBMCs isolated from WHV-infected animals with CH resulted in augmentation of WHV RNA expression in IELs and PBMCs in all three cases examined when compared to unstimulated control cells (**Figure 6a-c**). Remarkably, IELs showed on average much higher upregulation of WHV transcription than PBMCs, *i.e.,* 96.6-fold *vs.* 3.5-fold (**Figure 6d**). In contrast, exposure of LPLs to the same mitogenic stimulation overall appeared to be without measurable effect on the WHV RNA expression, although this replication intermediate had increased by 10-fold in 1/3 LPL isolates examined (**Figure 6b**). Cumulatively, the data suggested a stronger inclination of IELs to augment WHV transcription than that displayed by LPLs. Thus, in contrast to IELs, LPLs appeared to be less prone or unable to augment WHV RNA expression in response to mitogenic stimulation applied in this study that otherwise enhanced virus transcription in IELs and PBMCs (**Figure 6d**).

**Figure 6.**
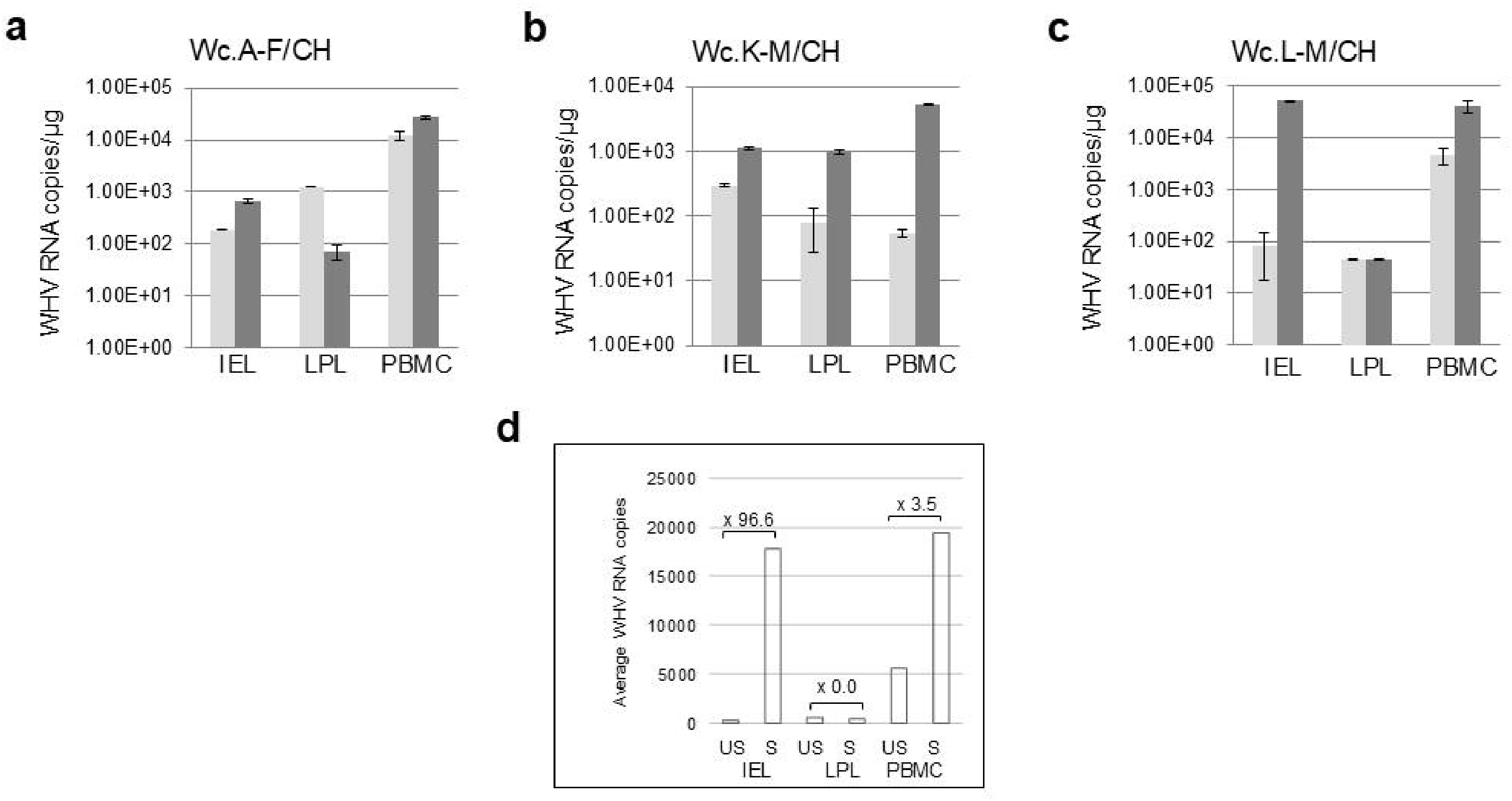
The effect of mitogenic stimulation on WHV transcription in IELs, LPLs and PBMCs from woodchucks with chronic WHV infection accompanied by hepatitis. Naïve and cultured with a PHA/PWM/rIL2 cocktail IELs, PLPs and PBMCs isolated from 3 chronically infected woodchucks (Wc.A-F/CH, Wc.K-M/CH and Wc.L-M/CH) were subjected to treatment with DNAase/trypsin/DNAase before RNA extraction and transcribed RNA was quantified for WHV specificity by qRT-PCR with WHV C gene-specific primers. **(a - c)** Unstimulated (gray bars) and mitogen-treated (black bars) IELs, LPLs and PBMCs obtained from individual animals. Bars represent the averages of WHV RNA copies/μg RNA of three technical repeats for RNA samples from each cell subtype from each animal and error bars show ranges in the copy numbers detected. **(d)** Presentation of overall fold increases in WHV RNA copy numbers identified in either each unstimulated (US) or stimulated (S) cell subtype.

## Discussion

The immune system remains under-appreciated reservoir of HBV and its close relative WHV in both symptomatic infection coinciding with CH and during asymptomatic virus persistence. Nonetheless, a wealth of accumulated data demonstrated that both viruses infect immune cells when investigated using highly sensitive and controlled techniques. There is increasingly strong clinical and epidemiological evidence pointing to the role of HBV in the pathogenesis of immunoproliferative disorders [17,57,58]. These pathobiological features are not unique among non-cytopathic viruses establishing persistent infections and are encountered in infections with hepatitis C virus (HCV), HIV type 1, Epstein Barr virus, cytomegalovirus, measles virus, and others [59–64]. Taking into consideration lymphotropic properties of HBV and WHV and the discoveries indicating that long-term persisting viruses could reside and replicate in the GALT [17,38–40,65], it was our long-standing interest to assess whether WHV propagates and persists in the GALT which constitutes the largest part of the body’s immune system. As our data showed, the woodchuck small intestine is an invariable site of WHV occurrence in both overt infection accompanied by CH and seropositive persistence continuing after resolution of hepatitis. On the other hand, WHV was rarely detectable in the total intestine tissue in seronegative POI. However, the intestine mucosal lymphocytes from animals with POI carried WHV. This is not unusual since a comparable finding was made in a low-level persistent infection with HCV where individual immune cell subsets carried replicating virus, while total PBMCs from which these cells originated appeared virus negative [61,66]. This supports a reasoning that mucosal T lymphocytes could be one of the predominant sites of WHV occurrence within the small intestine wall.

WHV persisted in the intestinal lymphocytes independently of whether animals developed overt CH or silent either seropositive or seronegative infection and endured in these cells for up to 4, 5.7 and 5.5 years, respectively. Thus, essentially throughout the natural woodchuck lifespan that rarely exceeds six years in animals maintained under laboratory conditions. The shorter observation of animals with CH was due to HCC development that is a common outcome of WHV-caused CH [8,48]. The period of WHV persistence, based on virus detection in the intestine tissue or the intestinal T lymphocytes isolated at necropsy, was consistent with the previously reported longevity of WHV persistence in lymphatic organs and PBMCs in the respective forms of WHV infection [17,26,33,48]. Overall, the estimated levels of WHV were comparable to those detected in PBMCs, bone marrows, and spleens in the previous studies in which the same high-sensitivity WHV detection methods were used [16,17,26,28,33]. Ultimately, WHV loads in hepatic tissue at necropsy in the investigated CH animals were usually a 10-100-fold greater than those in the intestines and ranged between 10^4^ and 10^7^ vge/µg DNA, those in SOI animals <10^3^ vge/µg DNA and were either undetectable or ≤10^2^ vge/µg DNA in animals with POI.

WHV cccDNA and WHV mRNA were identified in the intestinal lymphocytes in all three types of WHV infection examined. IELs and LPLs from woodchucks with CH tended to display WHV cccDNA more frequently than those from animals with SOI or POI (see **Table 2**). This was likely due to more robust replication coinciding with higher virus copy numbers per cell and a greater number of the cells infected. WHV genome transcription, as evidenced by detection of WHV mRNA, was evident in IELs in all three study groups and in LPLs from animals with CH. In addition, a single PPL preparation from a woodchuck with CH was WHV cccDNA reactive. Taken together, markers of WHV replication were identified in IELs and LPLs in all three categories of infection, while the data for PPLs were very limited but suggested that those cells might also support replication. The levels of WHV DNA replicative intermediates in the intestinal lymphocytes were closely comparable to or about 10-fold lower than those in lymphatic organs and PBMCs in the respective types of infection investigated previously [8,16,17,26,33].

WHV DNA and WHV cccDNA detected in the intestinal lymphocytes have originated from the intracellular compartment. This was verified by limited enzymatic digestion of WHV-infected IELs prior to DNA extraction and PCR amplification. As the results showed, the treatment had a marginal effect on the detection of WHV DNA and WHV cccDNA in IELs. This result is consistent with the previous data on HBV and WHV detections in the similarly treated circulating and immune organ-derived immune cells [16,23,27–29,32]. Overall, the data repeatedly demonstrated that both viruses could reside and replicate within the immune cells and that WHV released from the infected cells or the cells depleted of potentially cell surface-adsorbed virions and viral genomic material were infectious and liver pathogenic when administered to WHV-naïve animals [16,26,27,29].

The compelling evidence that the intestinal lymphocytes supported the long-term survival of biologically competent WHV was provided by inocula obtained from cultured IELs of animals with CH that triggered *de novo* WHV infection in healthy woodchucks. The infection was molecularly evident but immunovirologically silent and limited to PBMCs and lymphatic organs. As indicated before, such a profile typifies POI that is caused by WHV doses lower than 1 x 10^3^ virions or even by virus traces, which might be undetectable by very sensitive testing, as it also was the case in the current and previous studies [16,23,28,33,56,67]. The delay or absence of the liver involvement is a distinctive feature of POI that appears to be caused by a wild-type virus, but not by a particular WHV variant [29,32].

An exposure of lymphomononuclear cells to mitogens frequently augments replication of the harboured viruses and enhance the immune cells’ susceptibility to infection with a given virial pathogen. Stimulation with PHA and PWM, which activate T lymphocytes by binding to their sugar moiety receptors, has been found to modify expression and augment replication of HCV [54,61,68], measles virus [60], cytomegalovirus [69], human herpesvirus 6 [70], HIV type 1 [71], and others. Regarding WHV, its replication in PBMCs was also enhanced by exposure to lipopolysaccharide (LPS) and Concanavalin A (ConA), a T cell stimulating lectin [26,32,72]. In this regard, LPS is a highly potent activator of both lymphocytes and monocytes. It originates from the outer membrane of Gram-negative bacteria that includes *Escherichia coli,* a potentiality pathogenic microbe inhabiting healthy human gut. It has also been shown that the augmented or reactivated WHV expression coincides with secretion of viral particles with biophysical properties of complete virions capable of triggering infection in virus-naïve animals and cell cultures [16,27,29]. Based on the previous experience with detection of hepatotropic viruses in lymphomononuclear cells in subclinical infections, we examined the effect of combined PHA and PWM stimulation in the presence of T cell supporting IL-2, which *per se* does not influence cell activation, on WHV genome expression in IELs, LPLs and PBMCs derived from animals with overt CH. This treatment enhanced WHV transcription in IELs and to a lesser degree in PBMCs, but rarely in LPLs derived from the same animals. Quantification of WHV RNA suggested about a 100-fold greater level of replication in the stimulated than in unstimulated IELs and about a 30-fold higher replication in the stimulated IELs than in the stimulated PBMCs. This last finding needs to be interpreted considering that the baseline WHV transcription in unstimulated PBMCs was higher than in unstimulated IELs and that PBMCs are a mixture of immune cell types, while IELs are pure T cells. Nevertheless, the data clearly showed that the augmented WHV transcription was in response to the mitogenic stimulation applied and that IELs were better predisposed to upregulate WHV expression than PBMCs and LPLs under the same test conditions. More specifically, in contrast to IELs, LPLs did not respond or responded infrequently by increasing WHV RNA expression by a 10-fold in 1/3 LPL isolates examined. This difference might be due to the distinct phenotypic and functional characteristics of those lymphocytic subsets, as briefly outlined in the introduction. Nonetheless, although both cell types could support WHV replication, LPLs appeared to be unable or much less inclined to augment viral transcription in response to stimulation with PHA/PWM/IL2. This does not exclude that another extracellular stimulus would not enhance WHV replication in these cells. The example of such possibility was a progressively enhanced detection of HCV expression in PBMCs and PBMCs-derived immune cell subsets obtained from patients with subclinical HCV infection or CH type C after their stimulation with different combinations and concentrations of mitogenic stimuli [54,68]. Due to limitations in the numbers of the gut mucosal lymphocytes available for experimentation, these issues were not investigated in the current study.

A strong augmentation of WHV transcription in IELs following mitogenic stimulation occurred in the context of the cells perpetual state of immune activation [42,43]. This may suggest that hepadnavirus-infected IELs, due to their location and direct contact with the intestine content, might upregulate or reactivate virus replication in response to molecules with mitogenic properties from the intestine lumen. They may include bacterial LPS, products or structural components of living or degraded microbiota that reside in or are passing through the gut, and elements of food and condiments ingested. If so, this widely opens opportunities for the local temporal or protracted increases in hepadnaviral replication and virion assembly. The pathogenic significance of hepadnavirus replication in the intestinal mucosa, coinciding with possibility of recurring flares in virus propagation and with unvarying integration of its prooncogenic DNA into genomes of the cells infected, might relied not only on the providing reservoir from which hepadnavirus infection might be reactivated, but also as an inducer or a contributor to the intestinal mucosa inflammation and neoplastic transformation. The recent identification of HBV X gene transcripts in a significant (45%) portion of patients with ulcerative colitis suggests that HBV could be a contributor to the etiology of chronic inflammation of the intestinal mucosa [41,73].

Collectively and for the first time, our data provides evidence that the intestinal lymphatic tissue, similar as other components of the body’s immune system, is a site of the presence and replication of a hepadnavirus closely resembling HBV, both in overt infection coinciding with CH and during asymptomatic seropositive and seronegative virus persistence. The results suggest that the mucosal lymphocytes could be the main cell types where biologically competent hepadnavirus persists in intestine. The data also showed that hepadnaviral transcription in IELs could be upregulated by extracellular mitogenic stimuli, raising the possibility that *in vivo* exposure to mitogens from the gut lumen may have a similar effect. Thus, the pathogenic consequences of hepadnaviral infection of the intestinal mucosa should be taken into consideration. This may include virus contribution to local inflammatory and prooncogenic processes, as well as potentially constituting a threat to physical wellbeing due to reactivation of ongoing subclinical infection and a trigger of systemic immune tolerance aiding virus persistence. These hypothetical considerations require examination in further studies. Because of the high compatibility between the virological, immunological and pathogenic properties of WHV and HBV, the current data and the conclusions proposed could be transferable to HBV infection, and they could be considered when a chronic intestinal illness coincides with HBV infection.

## Data availability

Nucleotide sequences of woodchuck integrin α_E_:δ_7_ and α_4_:δ_7_ gene fragments identified in this study are available in the GenBank repository under accession numbers PZ229589 and PZ229590, respectively.

## Acknowledgements

The authors thank Colleen L. Trelegan for collection of samples and assistance in maintenance of the woodchuck research colony, and Annie Y. Chen for contributions to molecular evaluations of WHV infection profiles.

